# Parallel pathways evict distinct RNAs from mitotic chromosomes to enable chromosome individualization

**DOI:** 10.64898/2026.12.17.774866

**Authors:** Reito Watanabe, Kaitlyn Alimenti, Michael D. Blower

**Author notes:** Correspondence to: Michael Blower.

## Abstract

During mitosis chromosomes are condensed and restructured to promote accurate segregation to daughter cells. Mitotic chromosome restructuring includes the removal of nascent transcripts and lncRNAs from chromatin. Previous work demonstrated that prophase removal of cohesin from chromosome arms is critical for nascent transcript removal while phosphorylation of SAF-A/HNRNPU is critical for lncRNA dissociation from chromatin. However, whether these pathways operate as one mechanism or independently remains unknown. Here we use a series of genetically engineered cell lines to interrogate the relationship of mitotic RNA removal pathways. We show that removal of nascent RNA and lncRNAs from chromatin are genetically separable and the phenotypes of double mutants are additive. Additionally, we find that artificial tethering of RNA to mitotic chromosomes phenocopies the loss of both RNA removal pathways and leads to mislocalization of CENP-E, Aurora-B, and increased chromosome missegregation. Finally, we show that artificial RNA tethering to mitotic chromosomes can substitute for loss of Ki67 localization and rescue chromosome individualization. Collectively, our results show that cells possess multiple pathways to remove RNA from mitotic chromatin, which promotes normal centromere/kinetochore function and chromosome individualization.

## Introduction

During mitosis chromosomes are dramatically remodeled to facilitate accurate segregation to daughter cells. The most morphologically obvious change is the dramatic condensation of chromosomes which is facilitated by the action of Condensin I and II, Topoisomerase II, and changes in histone modifications (Gibcus *et al*., 2018; Beel *et al*., 2021; Schneider *et al*., 2022; Spicer and Gerlich, 2023). Concurrent with changes in chromosome structure are dramatic changes in the RNAs associated with chromosomes (Sparago *et al*., 2023).

As cells enter mitosis transcription by all three RNA polymerases is inhibited (Contreras and Perea-Resa, 2024). RNAPII inhibition is accomplished by phosphorylation of a variety of factors associated with transcriptional initiation and elongation. Interestingly, elongating RNAPII persists at the centromeres of most organisms where it plays a role in recruitment of the CPC to the inner centromere regions and to maintenance of centromeric cohesion (Liu *et al*., 2015; Perea-Resa and Blower, 2018; Yang *et al*., 2026). Centromere cohesion and mitotic transcription appear to form a positive feedback loop where cohesin is important for continued centromere transcription and centromere transcription is important for maintenance of centromere cohesion (Perea-Resa *et al*., 2020; Chen *et al*., 2021). Importantly, WAPL depletion, which results in cohesin distributed along the length of chromosome arms, results in retention of elongating RNAPII and nascent transcripts throughout mitotic chromosomes (Perea-Resa *et al*., 2020). Therefore, spatially controlled cohesin removal through the prophase pathway is important for proper silencing of transcription during mitosis.

In addition to nascent transcripts many other types of RNAs, predominantly lncRNAs, are also associated with interphase chromatin (Bell *et al*., 2018; Wu *et al*., 2019; Zhou *et al*., 2019). During mitosis the vast majority of lncRNAs dissociate from chromatin and are replaced by unprocessed or partially processed rRNA as part of the perichromosomal layer (Ma *et al*., 2022). lncRNA dissociation from chromatin is driven by phosphorylation of SAF-A/HNRNPU at two sites in the SAP DNA-binding domain (Sharp *et al*., 2020). Mutation of these phosphorylation sites to alanine results in the retention of SAF-A:RNA complexes on mitotic chromosomes and chromosome segregation errors. However, it is not known if the pathways that remove nascent RNA and lncRNA are separate.

Here we use a series of genetically engineered cell lines to investigate the relationship between removal of nascent transcripts and lncRNAs from mitotic chromosomes. We find that these pathways are genetically and functionally separate and that double mutants in both pathways have additive effects on chromosome segregation and cell growth. We show that artificial tethering of RNA to mitotic chromosomes phenocopies both RNA removal pathways and leads to chromosome segregation defects. Finally, we show that artificial RNA tethering can functionally replace the role of the perichromosomal layer in chromosome individualization. Collectively our results provide insight into the mechanisms and functions of RNA removal from mitotic chromosomes.

## Results

### Two separate pathways remove RNA from mitotic chromosomes

We previously found that chromosome associated RNAs are removed during mitosis through phosphorylation of the SAF-A SAP domain (Sharp *et al*., 2020). Additionally, we found that removal of transcription-associated nascent RNAs from chromosomes during mitosis required the prophase cohesion removal pathway and WAPL (Fig. 1A) (Perea-Resa *et al*., 2020). However, the relationship between these two mitotic RNA removal pathways was not clear. To address this question we created cell lines that allowed us to interrogate each pathway independently or in combination in both the DLD1 and RPE1 backgrounds. To manipulate the SAF-A RNA removal pathway we created cells with an Auxin Inducible Degron (AID) integrated into both copies of the SAF-A locus that also express either a dox-inducible copy of SAF-A-^WT^-GFP or SAF-A-^S16AS26A^-GFP (SAF-A-AA) which causes retention of RNA on mitotic chromosomes (Fig. 1C) (Sharp *et al*., 2020; Sharp *et al*., 2025). To manipulate the cohesin removal pathway we created a WAPL-AID cell line. To manipulate both pathways simultaneously we integrated the WAPL-AID construct into the SAF-A-AA cell background. Addition of dox and IAA resulted in replacement of endogenous SAF-A with either SAF-A WT or SAF-A-AA and simultaneous depletion of WAPL (Fig. 1B). To confirm that each cell line behaved as predicted we examined the localization of SAF-A and cohesin during mitosis in our cell lines. Cell lines expressing SAF-A-WT showed SAF-A exclusion from mitotic chromosomes, while cells expressing SAF-A-AA showed SAF-A retention on chromosomes (Fig. 1C). Control cells exhibited loss of Smc3 staining on chromosomes while cells depleted of WAPL showed the expected retention of Smc3 on mitotic chromosomes (Fig. 1C). Cells expressing SAF-A-AA and depleted of WAPL exhibited retention of both Smc3 and SAF-A on mitotic chromosomes (Fig. 1C, S1A). These results demonstrate that our cell lines behave as predicted from previous studies and allow the study of mitotic RNA removal pathways alone or in combination.

**Figure 1.**
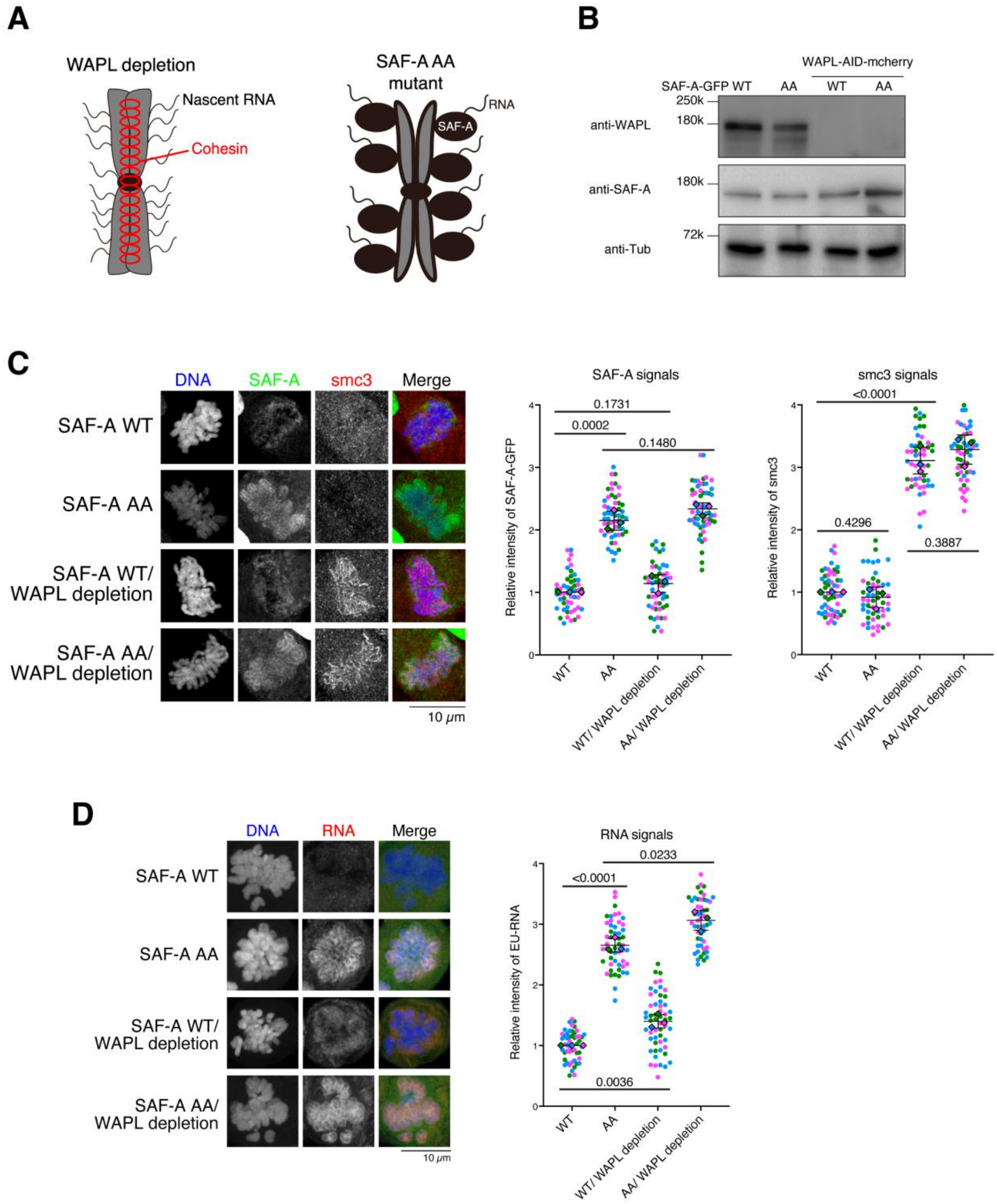
A. Model for RNA tethering to mitotic chromosomes observed following WAPL depletion or expression of SAF-A-AA. B. Western blot analysis of WAPL and SAF-A expression in single and double mutant cell lines. C. Immunofluorescence analysis of SAF-A and Smc3 localization in single and double mutant cell lines. Quantitation is from 3 biological replicates. D. Analysis of chromosomally-bound EU-labeled RNA in single and double mutant cell lines. Quantitative analysis is from 3 biological replicates.

### RNA removal pathways have distinct functional consequences during mitosis

To understand how each pathway impacts removal of chromosomal RNAs during mitosis we labeled all cellular transcripts with EU and examined the amount of RNA retained on mitotic chromosomes. Consistent with our previous results we detected very little RNA retained on mitotic chromosomes in control cells (Sharp *et al*., 2020). Expression of SAF-A-AA led to a nearly 3-fold increase in chromosomal RNA while WAPL depletion resulted in a smaller, ∼50% increase in chromosome bound RNA. Interestingly, we found that RNA accumulation on mitotic chromosomes was additive in the SAF-A-AA WAPL double mutant condition, suggesting that these two RNA removal pathways operate in parallel (Fig. 1D).

Previous work has shown that WAPL depletion or expression of SAF-A-AA as the sole source of SAF-A leads to defects in cell viability (Tedeschi *et al*., 2013; Sharp *et al*., 2025). To understand if loss of WAPL and expression of SAF-A-AA had additive effects on cell viability we examined cell growth in DLD1 (Fig. 2AB) and RPE1 (S1BC) cells with single or double pathway mutations. Consistent with previous work either WAPL depletion or expression of SAF-A-AA led to decreased cell viability and the double mutant had a strongly additive effect (Fig. 2AB, S1BC). We conclude that the SAF-A and WAPL RNA removal pathways act in parallel. Because WAPL depletion retains nascent transcripts while expression of SAF-A-AA retains chromatin-associated lncRNAs (Perea-Resa et al., 2020; Sharp et al., 2020), these two pathways likely remove distinct classes of RNA from mitotic chromosomes.

**Figure 2.**
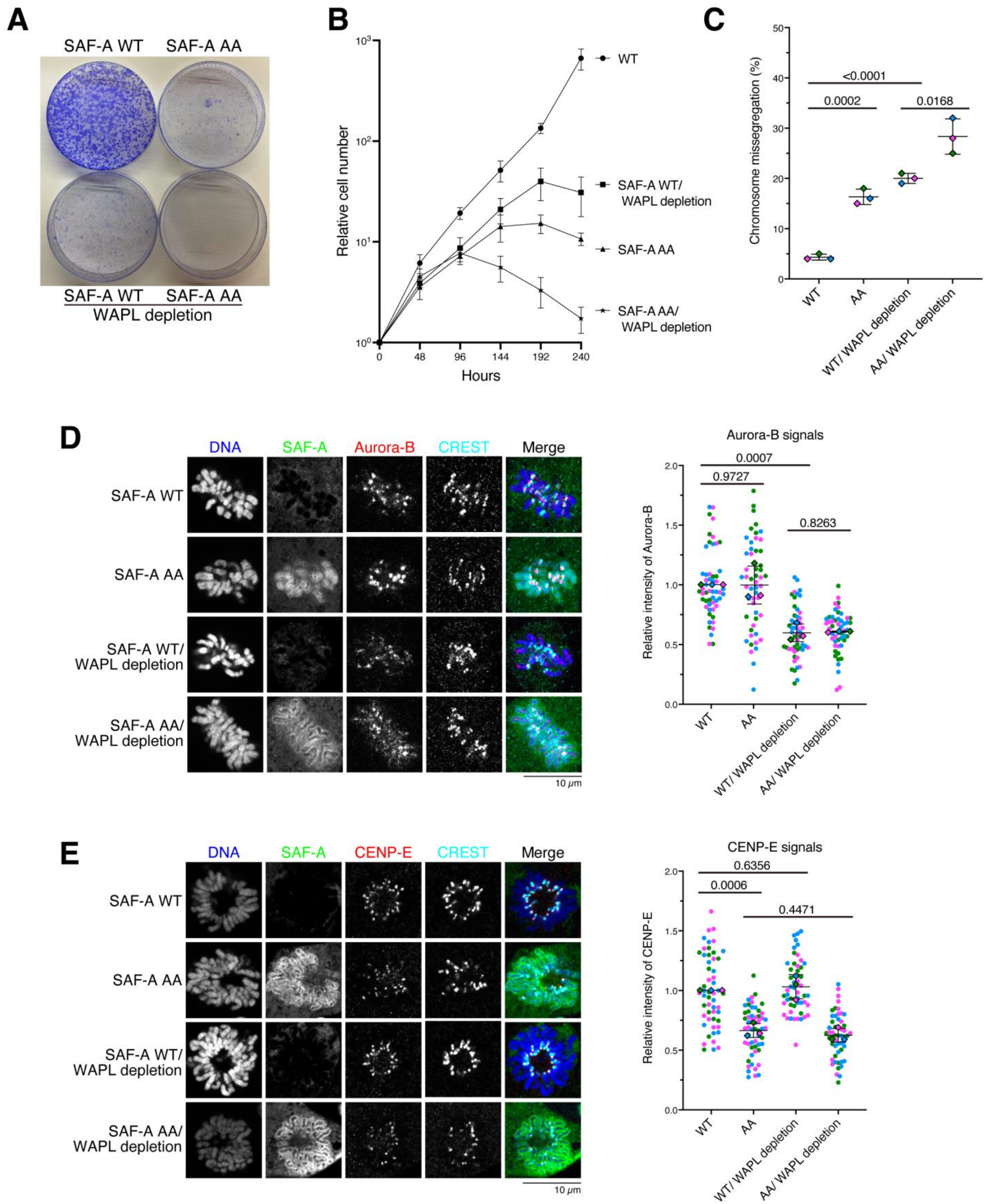
A. Colony formation following expression of SAF-A-AA, WAPL depletion, or both. B. Cell proliferation measured at various times following expression of SAF-A-AA, WAPL depletion, or both. C. Quantitation of chromosome missegregation in single and double mutant cell lines. Quantitation is from three biological replicates. D. Qualitative and quantitative analysis of Aurora-B localization in single and double mutant cell lines. Quantitative data are from 3 biological replicates. E. Qualitative and quantitative analysis of CENP-E localization in single and double mutant cell lines. Quantitative data are from 3 biological replicates.

Previous work has shown that WAPL depletion and expression of SAF-A-AA leads to chromosome segregation errors. To determine if these phenotypes are additive we examined chromosome segregation in each of our single and double mutant cell lines. Consistent with previous experiments we found that WAPL depletion and SAF-A-AA expression led to a statistically significant increase in chromosome segregation errors and that these defects were additive in the WAPL:SAF-A-AA double mutant (Fig. 2C). We previously found that WAPL depletion led to a loss of Aurora-B localization to centromeres and an increase in Aurora-B staining on chromosome arms (Perea-Resa *et al*., 2020). Expression of SAF-A-AA led to a decrease in CENP-E localization to kinetochores (Sharp *et al*., 2020). To determine how each mutant affected Aurora-B and CENP-E we stained for these proteins in each of our single and double mutant cell lines (Fig. 2DE). We found that WAPL depletion led to decreased Aurora-B staining at centromeres in both single and double mutant cell lines while Aurora-B staining was unaffected by expression of SAF-A-AA. In contrast, CENP-E was decreased at kinetochores by expression of SAF-A-AA and was unaffected by WAPL depletion. Double mutant cells exhibited both reduced Aurora-B at centromeres and reduced CENP-E at kinetochores, consistent with the interpretation that the SAF-A and WAPL RNA removal pathways function in parallel.

### Artificial RNA tethering to mitotic chromosomes phenocopies RNA removal mutants

WAPL depletion and expression of SAF-A-AA both lead to retention of RNA on mitotic chromosomes and cause defective chromosome segregation. However, each mutation also affects other processes such as RNA splicing and cohesin binding to chromatin, so it was not possible to directly link mitotic phenotypes to retention of RNA on mitotic chromosomes. To directly test the role of chromosome-bound RNA in the phenotypes observed following WAPL depletion and/or expression of SAF-A-AA we sought to create an artificial system to tether RNA to mitotic chromosomes. To create an RNA tethering system we fused the RGG RNA-binding domain of SAF-A to the LR domain of Ki67, which localizes to the chromosome periphery during mitosis (Cuylen *et al*., 2016; Garwain *et al*., 2021)(LR-RGG-WT). As a control we created the equivalent construct with a deletion of the 7 perfect RGG repeats, which we have previously shown dramatically reduces RNA binding *in vitro* and *in vivo* (Sharp *et al*., 2020; Sharp *et al*., 2026)(LR-RGG-Mut). We then stably integrated dox-inducible versions of each construct into DLD1 cells using a PiggyBac system (Fig. S2AB). Expression of both constructs led to stable binding to mitotic chromosomes for the duration of mitosis (Fig 3A). Expression of LR-RGG-WT led to the accumulation of RNA on chromosomes throughout mitosis while deletion of RGG1-7 led to an exclusion of RNA from mitotic chromosomes (Fig 3AB). To determine if RNA tethering to mitotic chromosomes led to changes in chromosome segregation we monitored mitotic fidelity in cells expressing LR-RGG-WT and LR-RGG-Mut. We found that expression of LR-RGG-WT led to a ∼12% rate of chromosome missegregation, significantly above the rate in uninduced control cells, whereas expression of the RNA-binding-deficient LR-RGG-Mut construct led to only a modest increase (Fig. 3C). Consistent with this result we observed that expression of LR-RGG-WT led to a decrease in Aurora-B localization to the centromere and a decrease in CENP-E localization at the kinetochores (Fig. 3DE). To further examine the consequences of tethering RNA to mitotic chromosomes we extended our analysis to RPE1 cells. We first asked whether a fusion of the Ki67-LR domain to full-length SAF-A could substitute for endogenous SAF-A (Fig. S3A). Notably, this chimera failed to rescue the proliferation defect caused by degradation of endogenous SAF-A, despite containing the entire SAF-A coding sequence (Fig. S3B). This result indicates that the proliferation defect does not arise from impairment of SAF-A function by the AA mutation, but rather that retention of SAF-A on chromosomes is itself detrimental to proliferation. Consistent with this interpretation, expression of a fusion of the Ki67-LR domain to the SAF-A RGG domain in cells that retained endogenous SAF-A dominantly retained RNA on mitotic chromosomes and decreased cell proliferation (Fig. S3B). Collectively, these results demonstrate that retention of RNA on mitotic chromosomes through WAPL depletion, expression of SAF-A-AA, or artificial tethering leads to aberrant localization of Aurora-B and CENP-E, contributes to mitotic chromosome segregation defects, and impairs cell proliferation.

**Figure 3.**
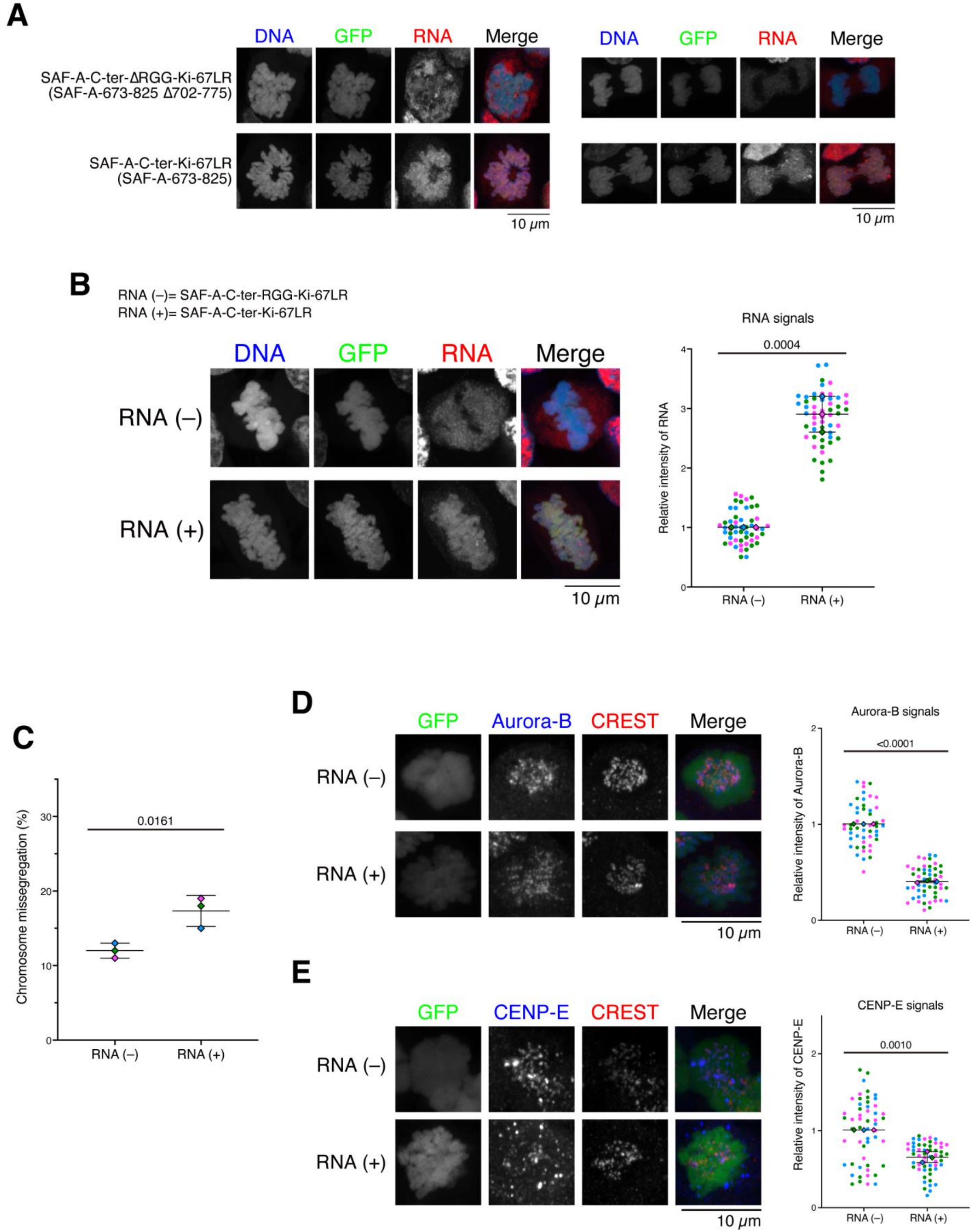
A. Localization of Ki67-LR-RGG-WT or Ki67-LR-RGG-Mut and EU-labeled RNA in prometaphase and anaphase. B. Localization of EU-labeled RNA in metaphase in cells expressing LR-RGG-WT or LR-RGG-Mut. C. Quantitation of chromosome segregation rates in cells expressing LR-RGG-WT and LR-RGG-Mut. Data are from three biological replicates. D. Qualitative and quantitative analysis of Aurora-B localization in cells expressing LR-RGG-WT and LR-RGG-Mut. Quantitative data are from 3 biological replicates. E. Qualitative and quantitative analysis of CENP-E localization in cells expressing LR-RGG-WT and LR-RGG-Mut. Quantitative data are from 3 biological replicates.

### RNA tethering to mitotic chromosomes is sufficient for chromosome individualization

Previous work has shown that Ki67 acts as a surfactant during mitosis and localizes to the surface of mitotic chromosomes to promote chromosome individualization (Booth *et al*., 2014; Cuylen *et al*., 2016). Ki67 knockout or knockdown results in an amorphous mass of chromosomes during mitosis. During characterization of our LR-RGG cell lines we noticed that expression of LR-RGG-Mut resulted in a chromosomal morphology resembling that of Ki67-depleted cells (Fig. 4A). To confirm that loss of Ki67 in DLD1 cells results in the same phenotype as has been reported in other cell types we used a Ki67-mAID-SNAP DLD1 cell line (Alimenti and Blower, 2026). Addition of 5-Ph-IAA resulted in loss of Ki67 staining on mitotic chromosomes and loss of chromosome individualization as previously reported (Fig. 4A). When we analyzed Ki67 staining in cells expressing LR-RGG constructs we noted that Ki67 levels were dramatically reduced on mitotic chromosomes, and that this reduction was comparable in cells expressing LR-RGG-WT and LR-RGG-Mut, suggesting that expression of LR-RGG fusions displaces endogenous Ki67 from chromosomes irrespective of RNA binding (Fig. 4A). Consistent with the loss of Ki67, cells expressing LR-RGG-Mut exhibited a reduction in mitotic chromosome size in addition to the loss of chromosome individualization, recapitulating the morphology observed following Ki67 degradation. Interestingly, we found that expression of LR-RGG-WT rescued both chromosome individualization and chromosome size even though endogenous Ki67 remained displaced from chromosomes (Fig. 4A). To determine how displacement of Ki67 affected chromosomal RNA we examined EU-labeled RNA in cells depleted of Ki67 or expressing LR-RGG constructs (Fig. 4B). Degradation of Ki67 resulted in a small but reproducible reduction of RNA on mitotic chromosomes, consistent with recent work (Ma *et al*., 2022; Hernandez-Armendariz *et al*., 2024). In cells expressing LR-RGG-Mut, chromosomal RNA was only modestly reduced, yet we observed extrachromosomal RNA foci characteristic of Ki67 degradation. In contrast, expression of LR-RGG-WT restored RNA to mitotic chromosomes and significantly rescued chromosome morphology, even though Ki67 levels remained comparable to those in LR-RGG-Mut cells. These results demonstrate that RNA artificially tethered to mitotic chromosomes is sufficient to maintain chromosome morphology in the absence of chromosome-bound Ki67. However, the presence of RNA on mitotic chromosomes leads to segregation defects suggesting that replacement of chromosomal RNA with Ki67 is required for normal mitotic progression.

**Figure 4.**
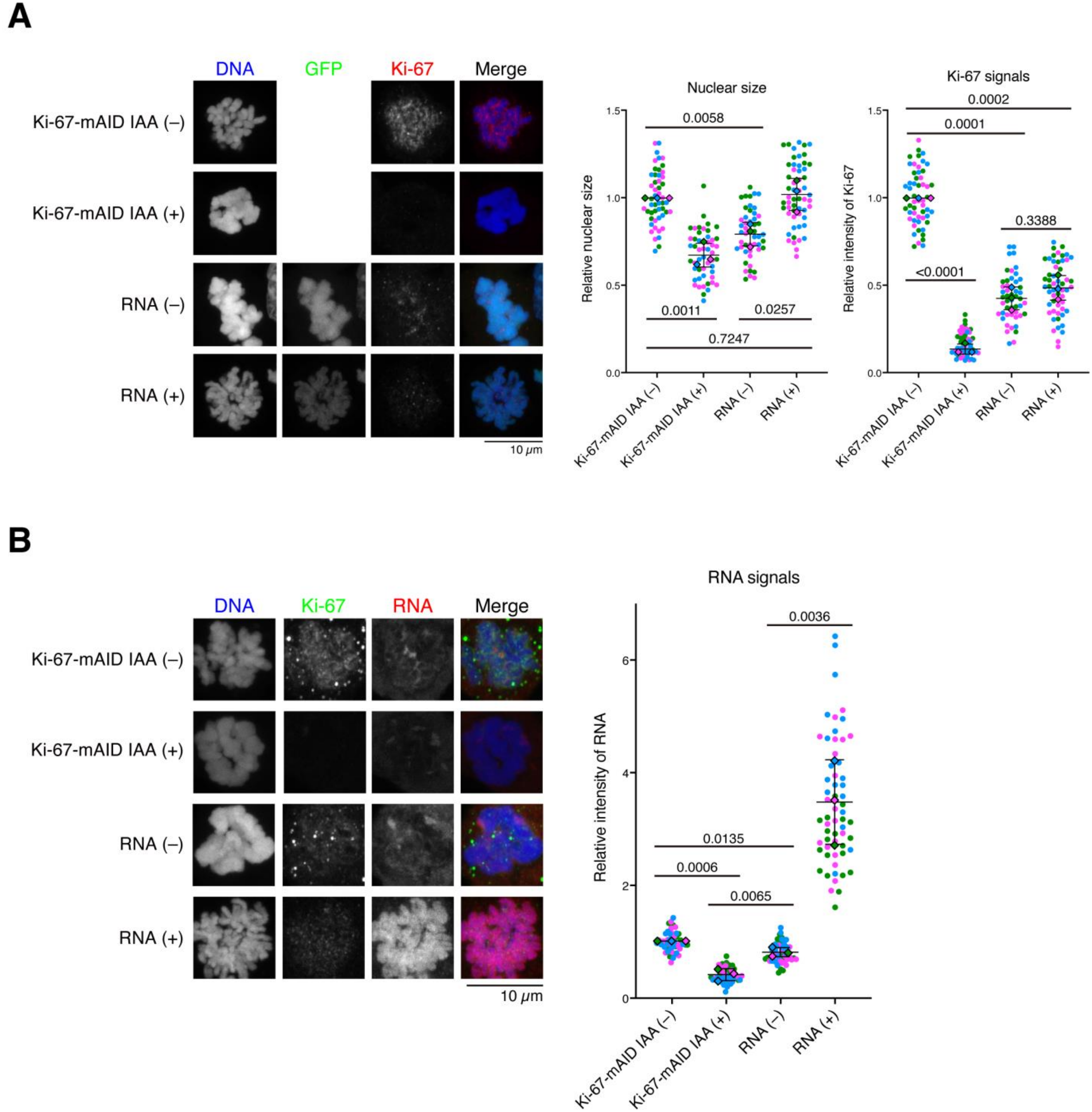
A. Qualitative and quantitative analysis of relative nuclear size and Ki67 in DLD1 Ki67-mAID-SNAP cells with and without 5-Ph-IAA treatment and in cells expressing LR-RGG-WT or LR-RGG-Mut. Quantitative data are from 3 biological replicates. B. Qualitative and quantitative analysis of chromosomally-bound EU-labeled RNA in indicated cell lines. Quantitative data are from 3 biological replicates.

## Discussion

In this work we demonstrate that two distinct and parallel pathways remove RNA from mitotic chromosomes. Mutations in WAPL lead to retention of elongating RNAPII on mitotic chromosomes as well as nascent RNA transcripts (Perea-Resa *et al*., 2020). Mutation of Aurora-B phosphorylation sites in the SAF-A DNA binding domain led to the retention of interphase chromosome-associated RNAs on mitotic chromosomes (Sharp *et al*., 2020). Interestingly, we find that these pathways are genetically distinct and that double mutants lead to additive effects that lead to increased chromosome missegregation rates and decreased cell viability. Importantly, we created an artificial RNA tethering system that recapitulated all the phenotypes observed upon mutation of RNA removal pathway genes. From this work we conclude that removal of multiple classes of RNA from mitotic chromosomes is essential for normal progression through mitosis.

Our analysis of RNA removal mutants in the same cell background allowed us to directly compare the amounts of RNA removed by each pathway. We find that WAPL mutation and retention of RNAPII pS2 on mitotic chromosomes results in a modest increase in chromosomal RNA which leads to the mislocalization of Aurora-B from inner centromere regions. Recent work has demonstrated that Sgo1 is recruited to R-loops at centromeres, so Sgo1 and Aurora-B may mislocalize to chromosome arms in the WAPL mutant as a result of an increase in chromosomal R-loops during mitosis (Yang *et al*., 2026). Mutation of the SAF-A phosphorylation site resulted in a much higher level of chromosomally retained RNA and mislocalization of CENP-E. Interestingly, double mutants (WAPL depletion + SAF-A-AA) resulted in an additive effect on both the amount of RNA retained on chromosomes and the phenotypic consequences. Taken together our results support the existence of two distinct RNA removal pathways that function independently to promote normal chromosome segregation.

During mitosis the surface of mitotic chromosomes are coated with the perichromosomal layer, which is composed of remnants of the nucleolus and may comprise up to 30-40% of the mass of each chromosome (Booth *et al*., 2016; Booth and Earnshaw, 2017). The foundation of the perichromosomal layer is Ki67 which binds directly to chromatin and is required for the recruitment of all perichromosomal layer components (Booth *et al*., 2014). Previous work has suggested that Ki67 serves as a ‘surfactant’ to help individualize chromosomes in mitosis as mutation of Ki67 results in an undifferentiated mass of chromatin (Cuylen *et al*., 2016). Subsequent work demonstrated that Ki67 is responsible for the recruitment of unprocessed rRNA to the chromosomal surface during mitosis and that pre-rRNA is responsible for assembly of the perichromosomal layer (Ma *et al*., 2022).

Ki67 has been proposed to act as a steric and electrostatic barrier, as the ability of Ki67 truncations to disperse chromosomes correlates with their size and net charge (Cuylen *et al*., 2016), and mitotic phosphorylation has been suggested to confer a net negative charge on Ki67 and to extend the molecule away from the chromosome surface (Hernandez-Armendariz *et al*., 2024). Because Ki67 also recruits pre-rRNA to the chromosome periphery, loss of Ki67 removes both the protein brush and the negatively charged RNA that it recruits. Chromosome individualization therefore appears to depend on the accumulation of negative charge at the chromosome surface from both sources.

The perichromosomal layer may serve as a mechanism to ensure equal distribution of nucleolar components during mitosis as mutation of Ki67 results in nucleolar morphology defects following mitosis but not chromosome segregation defects (Booth *et al*., 2014). As an orthogonal RNA tethering system we used the LR domain of Ki67 to target mitotic chromosomes fused to the RGG RNA-binding domain from SAF-A. Interestingly, this construct displaced endogenous Ki67 from chromosomes irrespective of its ability to bind RNA. In cells expressing the RNA-binding-deficient construct, neither source of negative charge was present and chromosomes failed to individualize. In contrast, tethering RNA to mitotic chromosomes restored normal chromosome morphology even though Ki67 remained displaced, indicating that the RNA itself is sufficient to substitute for Ki67 in this function. This result suggests that the surfactant function of Ki67 is mediated largely through the RNA it recruits, rather than through the protein itself. However, artificial RNA tethering by LR-RGG-WT resulted in mislocalization of both Aurora-B and CENP-E suggesting that the class of RNAs tethered to mitotic chromosomes promotes different functional outcomes. In the future it will be important to understand how different classes of RNAs on mitotic chromosomes result in different binding partners and functions.

## MATERIALS AND METHODS

### Cell culture

DLD1 cells were cultured in RPMI-1640 (Sigma) + 10% FBS (Cytivia) + Pen/Strep. RPE1 cells were cultured in DMEM/F12 (Sigma) + 10% FBS (Cytivia) + Pen/Strep + 1.5 g/l sodium bicarbonate. To induce AID-tagged SAF-A degradation, cells were treated with 1 mM IAA overnight. To express GFP-fused proteins, cells were treated with doxycycline overnight. SAF-A WT and AA mutant constructs were induced with 1 μg/ml doxycycline. Ki67 LR fusion constructs were induced with 1 ng/ml doxycycline in DLD1 cells and 1 μg/ml doxycycline in RPE1 cells. To induce degradation of mAID-SNAP-tagged Ki67, cells were treated with 1 µM 5-Ph-IAA overnight.

### Cell lines

The DLD1 and RPE1 SAF-A-mAID cell lines expressing doxycycline-inducible SAF-A-WT-GFP or SAF-A-S16AS26A-GFP (AA) were described previously (Sharp *et al*., 2020). These lines constitutively express OsTIR1 and use the original AID system, in which degradation of AID-tagged SAF-A and WAPL is induced with IAA. The WAPL-AID and LR-RGG-expressing cell lines were generated in this background, allowing endogenous SAF-A to be degraded while the indicated construct was expressed. The DLD-1 Ki67-mAID-SNAP cell line (AID2 system, OsTIR1(F74G) at the AAVS1 locus) was generated and validated as described in Alimenti and Blower 2026. Ki67 degradation was induced with 5-Ph-IAA. CRISPR-Cas9-mediated knock-in was performed as described previously (Watanabe *et al*., 2025). For DLD1 cells, plasmids were introduced using Lipofectamine 3000 (Thermo) according to the manufacturer’s instructions. Plasmid DNA (2.5 μg) and Lipofectamine 3000 were combined in 500 µl of Opti-MEM, incubated for 20 minutes at room temperature, and added to cells maintained in antibiotic-free medium. For RPE1 cells, plasmids were introduced by electroporation using a 4D-Nucleofector (Lonza). Plasmid DNA (1.0 μg) was mixed with cells resuspended in Nucleofector solution (Lonza), and the mixture was electroporated according to the manufacturer’s instructions. Beginning 72 hours after transfection, cells were selected with the appropriate drug for 2 weeks.

### Plasmid constructions

All plasmid constructs were created using In-Fusion cloning. The Ki67-mAID-SNAP targeting construct was generated as described in Alimenti and Blower 2026. The WAPL-AID targeting construct was described previously (Perea-Resa *et al*., 2020). The Ki67 LR fusion constructs (LR-RGG-WT and LR-RGG-Mut) were placed under the control of a doxycycline-inducible promoter. For expression in DLD1 cells, the doxycycline-inducible cassette was cloned into a PiggyBac vector and integrated into the genome by co-transfection with a PiggyBac transposase-expressing plasmid. For expression in RPE1 cells, the same doxycycline-inducible cassette was knocked into the AAVS1 safe-harbor locus by homology-directed repair.

### Immunoblotting

DLD1 and RPE1 cells were trypsinized and harvested, washed with PBS, and suspended in 1× Laemmli sample buffer (LSB; final 2 × 10^4 cells/µl) followed by sonication and heating for 5 min at 96°C. Proteins were separated on a handmade 7.5% SDS-PAGE gel and transferred to Immobilon (Millipore) by Trans-Blot Turbo (Bio-Rad) with 2.5 A for 12 min. Membranes were washed with PBS + 0.2vol/vol% Tween 20 and blocked with PBS + 0.2vol/vol% Tween 20 supplemented with 5% skim milk for 20 min at room temperature. Then, membranes were washed with PBS + 2vol/vol% 0.2vol/vol% Tween 20 for 5 min three times and incubated with primary antibody in Western Blocker and Signal Enhancer (MP) overnight at 4°C. Then, membranes were washed with PBS + 2vol/vol% 0.2vol/vol% Tween 20 for 5 min three times and incubated with secondary antibody in Western Blocker and Signal Enhancer (MP) for 1 hour at room temperature. Then, membranes were washed with PBS + 2vol/vol% 0.2vol/vol% Tween 20 for 5 min three times and incubated with Immobilon ECL Ultra Western HRP Substrate (Millipore) for 5 min, then scanned in a ChemiDoc MP imager (Bio-Rad).

The following primary antibodies were used: rabbit anti-SAF-A (1/1000; Abcam ab20666), rabbit anti-WAPL (1/1000; Proteintech 16370-1-AP), and mouse anti-α-Tubulin (1/10000; Sigma T9026). For secondary antibody, HRP conjugated antibodies were used.

### Cell counting

To count the number of DLD1 and RPE1 cells, the culture medium was removed using an aspirator. Then, 2.5 g/liter of Trypsin 1 mmol/liter EDTA solution (Gibco) was added and incubated for 5 min at 37°C. The same amount of complete culture medium as Trypsin was added to stop trypsinization. The cell solution was mixed with the same volume of 0.4 wt/vol% Trypan Blue Solution, and cell numbers were counted using a Countess II automated cell counter (Thermo).

### Colony formation

Cells were seeded at 1 × 10^4 cells per well of a 6-well plate and cultured for 1 week in the presence of doxycycline and/or IAA as indicated. Colonies were then washed with PBS and stained with 0.5% (w/v) crystal violet in 20% methanol for 15 min at room temperature, washed with water, and air-dried. Plates were scanned and representative images from three biological replicates are shown.

### Cell fixation and immunofluorescence

Cells were fixed with 4% PFA (Electron Microscopy Sciences) in PBS for 10 min at room temperature. Fixed cells were permeabilized by incubation in PBS + 0.5vol/vol% Triton X-100 for 15 min at room temperature, then cells were washed with PBS + 0.2vol/vol% Tween 20. The following antibodies were used for immunofluorescence: human anti-CREST (Immunovision HCT-100), rabbit anti-Smc3 (Abcam ab9263), mouse anti-Aurora-B (BD Transduction Laboratories 611082), rabbit anti-CENP-E (Cytoskeleton 14977), and mouse anti-Ki67 (BD Transduction Laboratories 610969). Cells were incubated with the primary antibody for 1 hour at 37°C. Cells were washed 3 × 5 min with PBS + 0.2vol/vol% Tween 20 and then incubated with secondary antibody for 1 hour. Cells were washed 3 × 5 min with PBS + 0.2vol/vol% Tween 20. Cells were postfixed with 4% PFA in PBS for 10 min at room temperature. DNA was stained with DAPI, and coverslips were mounted in VECTASHIELD Antifade Mounting Medium (Vector Laboratories).

### 5EU-RNA labeling with SAF-A immunofluorescence

5EU-RNA was detected essentially as described (Sharp *et al*., 2020). In brief, RNA was labeled for 2 h with 1 mM of the 5EU (E10345; Thermo Fisher Scientific). After immunofluorescence of SAF-A with RNasin® Plus Ribonuclease Inhibitor, EU-RNA was detected with Alexa Fluor 594 azide using the Click-iT RNA Imaging Kit (C10330; Thermo Fisher Scientific) according to the manufacturer’s instructions.

### Image acquisition and analysis

All images were acquired using a Nikon A1R confocal microscope equipped with a 60 × 1.4NA Vc lens and laser lines at 405, 488, 562, and 647 nm. Images were collected using a scan zoom of 2× or 4× (140 or 70 nm/pixel) using a galvano scanner. Images were acquired as Z stacks spaced 0.2 µm apart. Each experiment was repeated in three biological replicates. The fluorescence intensity of EU-RNA, SAF-A-GFP, Smc3, Aurora-B, CENP-E, and Ki67 signals was measured in the nucleus of each cell using a script in Fiji. For centromere signals, images were first subjected to maximum intensity projection, and nuclei were identified using the thresholding of the DAPI staining channel. CREST channel signals present within the nuclear regions were then masked, and the signal intensities of Aurora-B or CENP-E were measured in each masked area of the CREST channel. For EU-RNA, SAF-A-GFP, Smc3, and Ki67 analysis, one dot indicated one cell’s signal intensity in each nuclear area. For signals on centromeres analysis, one dot indicated one centromere’s signal intensity per centromere area. For each experiment, fluorescence intensity was normalized to the average intensity of untreated control cells. To quantify chromosome missegregation, anaphase and telophase cells were identified by DAPI staining, and cells containing lagging chromosomes, chromatin bridges, or acentric fragments were scored together as missegregation events and expressed as a percentage of total anaphase and telophase cells. At least 50 cells were scored for each cell line in each of three biological replicates, and the values shown are the average of the three replicates. For nuclear size measurement, nuclei were identified using the thresholding of the DAPI staining channel and normalized to the average size of untreated control cells. Data are shown as mean ± SD of three independent assays. Conditions were compared using a two-tailed unpaired t-test on the means of the three independent experiments.

## Acknowledgements

We thank the members of the Blower lab for their suggestions and contributions to this paper. We also thank Dr. Paul Kaufman for providing the Ki67 plasmids. This work was supported by funding from the NIH/National Institute of General Medical Sciences to M.D.B. (5RO1-GM122893), the Overseas Research Fellowships of the JSPS/Japan Society for the Promotion of Science to R.W.

---

**Figure S1.**
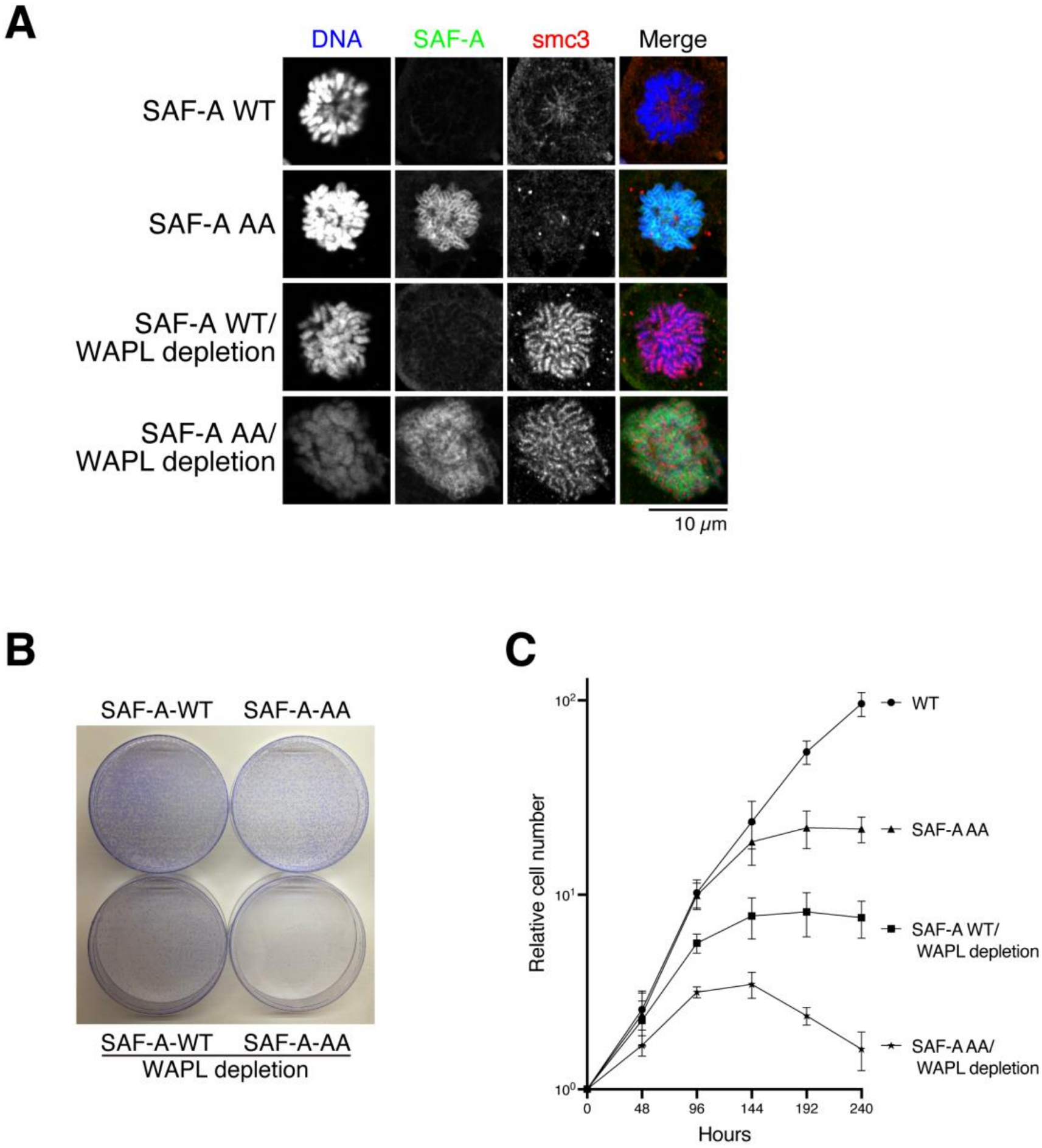
A. Immunofluorescence analysis of SAF-A and Smc3 localization in single and double mutant RPE1 cell lines. B. Colony formation in single and double mutant RPE1 cell lines. C. Cell proliferation in single and double mutant RPE1 cell lines.

**Figure S2.**
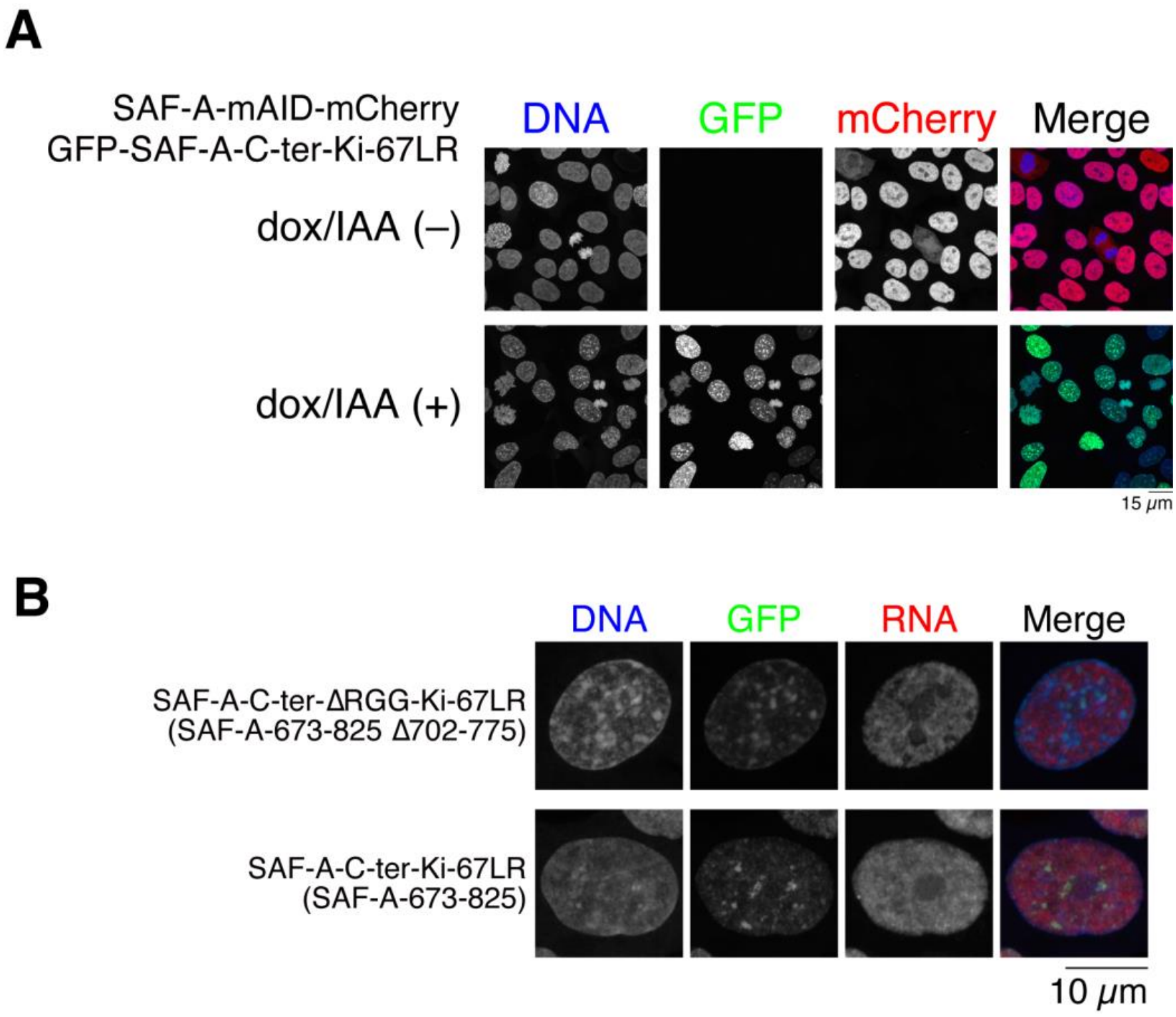
A. Fluorescence analysis demonstrating simultaneous depletion of endogenous SAF-A and replacement with LR-RGG (WT or Mut). B. Interphase localization of LR-RGG-WT and LR-RGG-Mut in DLD1 cells.

**Figure S3.**
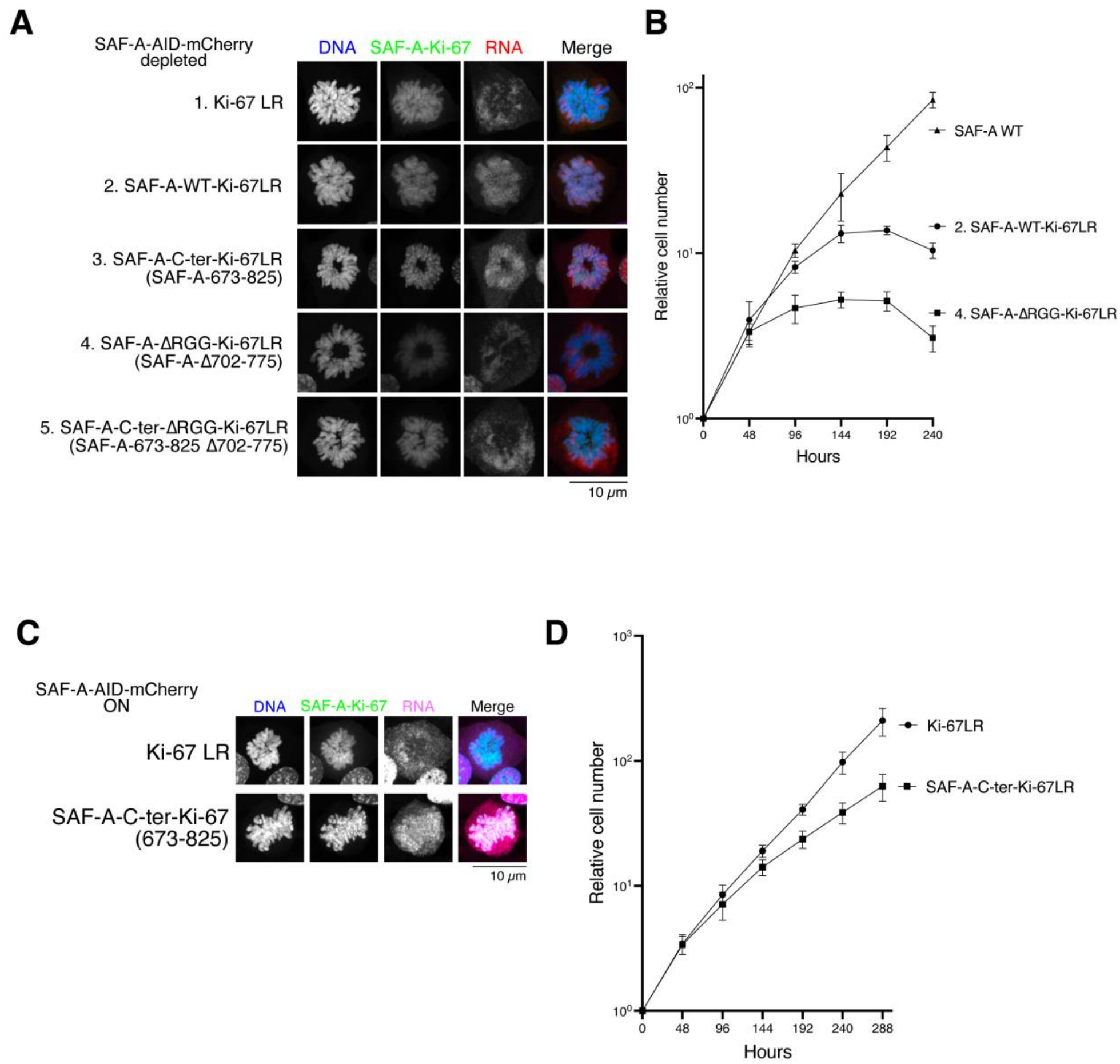
A. Localization of SAF-A and EU-labeled RNA in cells expressing fusions of the Ki67-LR domain to full-length SAF-A or the SAF-A RGG domain with or without deletion of the 7 perfect RGG repeats. B. Cell proliferation in cells depleted of SAF-A and expressing the constructs shown in panel A.

